# Reconstruction of Innate Lymphoid cell development Informed by an *In Vitro* Differentiation Model

**DOI:** 10.64898/2026.12.23.776297

**Authors:** Gleb Turchinovich, Zoe Rebischung, Daniel Stähli, Annick Peter, Daniela Finke

**Affiliations:** Department of Biomedicine, University of Basel and University Children’s Hospital, Basel, Switzerland; Swiss Institute of Bioinformatics, Switzerland

## Abstract

As innate lymphoid cells (ILCs) arise from rare ILC progenitors (ILCp) that develop asynchronously, the progenitor pool is, at any given time, a mixture of developmental stages that the surface markers identifying progenitors capture only as snapshots, and a continuous reference against which these snapshots could be staged has been lacking. Through overexpression of *Id2* in immortalized bone-marrow-derived early progenitors and co-culture with Notch-ligand-expressing stromal cells, we establish an *in vitro* ILC differentiation system that reproduces ILC development with remarkable fidelity. Upon adoptive transfer into lymphopenic hosts, generated cells gave rise exclusively to ILCs, confirming their bona fide ILCp identity. Single-cell transcriptome analysis of regularly sampled cultures reconstructed the complete ILCp developmental branch, from undifferentiated progenitors at its root to mature ILCp. The trajectory revealed a common ILC/DC progenitor stage, whereas *ex vivo* all-lymphoid progenitors (ALPs) showed no substantial overlap with it, indicating that, within this system, ILCp specification proceeds largely independently of an ALP/CLP-like transcriptional state. The reconstruction established flow-cytometric markers that serve as proxies for ILCp developmental age, identifying and stratifying ILCp subsets in the bone marrow and liver. Applied to published *ex vivo* single-cell data, the trajectory assigned earlier developmental ages to ILCp lacking a key developmental regulator *Tcf7* than to their wild-type counterparts, demonstrating its ability to predict the partial developmental arrest of *Tcf7*-deficient progenitors. In sum, this reference trajectory captures the entire continuum of ILCp development and assigns a developmental age, turning a set of progenitor states into an ordered sequence of developmental events.

## Introduction

Innate lymphoid cells (ILCs) represent a functionally diverse group of immune cells that play vital roles in orchestrating early immune responses and maintaining tissue integrity. While they share effector capabilities with T cells, ILCs are fundamentally distinguished by their lack of somatically generated antigen receptors. Traditionally, these cells have been classified into three major groups based on their effector functions and the expression of key transcription factors at maturity: Group 1 ILCs (comprising NK cells and ILC1s), which are characterized by T-bet expression, as well as Group 2 and Group 3 ILCs [1]. The ontogeny of the ILC lineage spans fetal and adult hematopoiesis, proceeding in the fetal liver before birth and in the bone marrow (BM) thereafter. ILC development is generally traced to hematopoietic stem cells (HSCs) via all-lymphoid progenitors (ALPs). These ALPs represent a population of common lymphoid progenitors (CLPs) — operationally defined as Lin^−^ c-Kit^+^ 2B4^+^ α4β7^−^ Flt3^high^ IL-7Rα^+^ cells [2] — that possess efficient lymphoid potential but also retain a degree of myeloid and dendritic cell lineage potential. Recent single-cell transcriptomics and fate-mapping studies have resolved intermediate progenitor stages linking ALPs to committed ILC lineages. Along this continuum, early progenitors acquire ILC specification, and a subsequent commitment step brings up the ILC controller genes while extinguishing expression of the myeloid-lineage factors *Spi1* and *Irf8* and epigenetically priming the lineage-defining sites [2–4]. Id2 was the founding transcriptional regulator of ILC and NK cell development: peripheral lymphoid organs and natural killer cells fail to develop in Id2-deficient mice [5], and Id2-mediated suppression of E protein activity is required for the development of mature NK and lymphoid tissue-inducing (LTi) cells [6]. NFIL3 acts upstream of Id2 driving its expression in early lymphoid progenitors [7] and supports the development of all ILC subsets in adult mice, while thymic T cell development proceeds normally in its absence [7–10]. Forced NFIL3 expression in ALPs suffices to switch on this entire module and drive *in vitro* ILC development [11]. TOX carries specification forward from the earliest progenitors [8]. TCF-1 enforces the commitment checkpoint that yields committed ILC progenitors [2]. GATA3, with TCF-1, provides the epigenetic priming toward individual ILC fates [4, 12]. The committed ILCp module also recruits controllers such as PLZF and Bcl11b. Notch signaling, by contrast, is not strictly required for ILC development *in vivo*, although it can instruct and sustain ILC-like programs *in vitro* [13–14]. Despite significant progress in delineating these developmental pathways, several fundamental questions remain, including how ILC specification unfolds in developmental time and at which stages committed lineages branch off. However, addressing these questions is limited by how ILC progenitors are operationally defined: they are rare, progress asynchronously along the differentiation continuum, and are identified by surface-marker combinations that capture snapshots rather than developmental stages. As a result, neither gate purity nor marker phenotype conveys developmental age, and progenitor populations cannot be compared on a common scale across studies, tissues or mutant backgrounds. A continuous reference against which any ILC progenitor could be staged has been lacking.

Here, we establish such a reference: an *in vitro* differentiation system that generates bona fide ILC progenitors from NUPA10hd cells — BM-derived progenitors immortalized by expression of the NUP98-Hoxa10HD fusion protein, which preserves the stemness of cultured progenitors [15]. The reconstruction resolves how ILC specification unfolds in developmental time and where alternative lineages diverge, and it assigns developmental ages to previously defined progenitor populations by mapping them onto the inferred trajectory.

## Results

### Id2 overexpression instructs ILCp-like differentiation in the presence of Notch ligands

Id2 occupies a central position in the transcriptional network specifying the ILC lineage [5–6, 16]. To generate ILCp-like cells *in vitro*, we took advantage of NUPA10hd-immortalized hematopoietic progenitors [15], which expand indefinitely in culture while retaining multipotent potential. Progenitors were transduced with an Id2-expressing retrovirus containing a GFP reporter or an empty-vector control and cultured on OP9 or OP9-DL1 stromal monolayers in the presence of Flt3L, IL-2 and IL-7. Within one week, Id2-transduced cultures on OP9-DL1 contained a distinct GFP^+^ Ly6C^−^ α4β7^+^ population that was virtually absent from empty-vector cultures and from Id2-transduced cells cultured on parental OP9 (Fig. 1A). The frequency of GFP^+^ Ly6C^−^ α4β7^+^ cells then increased progressively over four weeks of culture (Fig. 1B), and the resulting cells expressed a core ILCp surface module — IL-18Rα, PD-1, TCF-1, PLZF and GATA3 — characteristic of *ex vivo* ILC progenitors [17–20] (Fig. 1C). Notably, this differentiation required DL1-expressing stroma, as parental OP9 monolayers did not support the emergence of α4β7^+^ TCF-1^+^ PLZF^+^ cells [13]. Single-cell RNA-seq of cultures harvested after 0, 1, 2 and 3 weeks confirmed these observations at transcriptomic resolution: cells cultured on OP9-DL1 segregated into a distinct cluster on the UMAP projection and expressed the ILCp-defining genes such as *Itga4, Zbtb16, Il18r1, Tcf7, Pdcd1* and *Gata3* (Fig. 1D, E).

**Figure 1.**
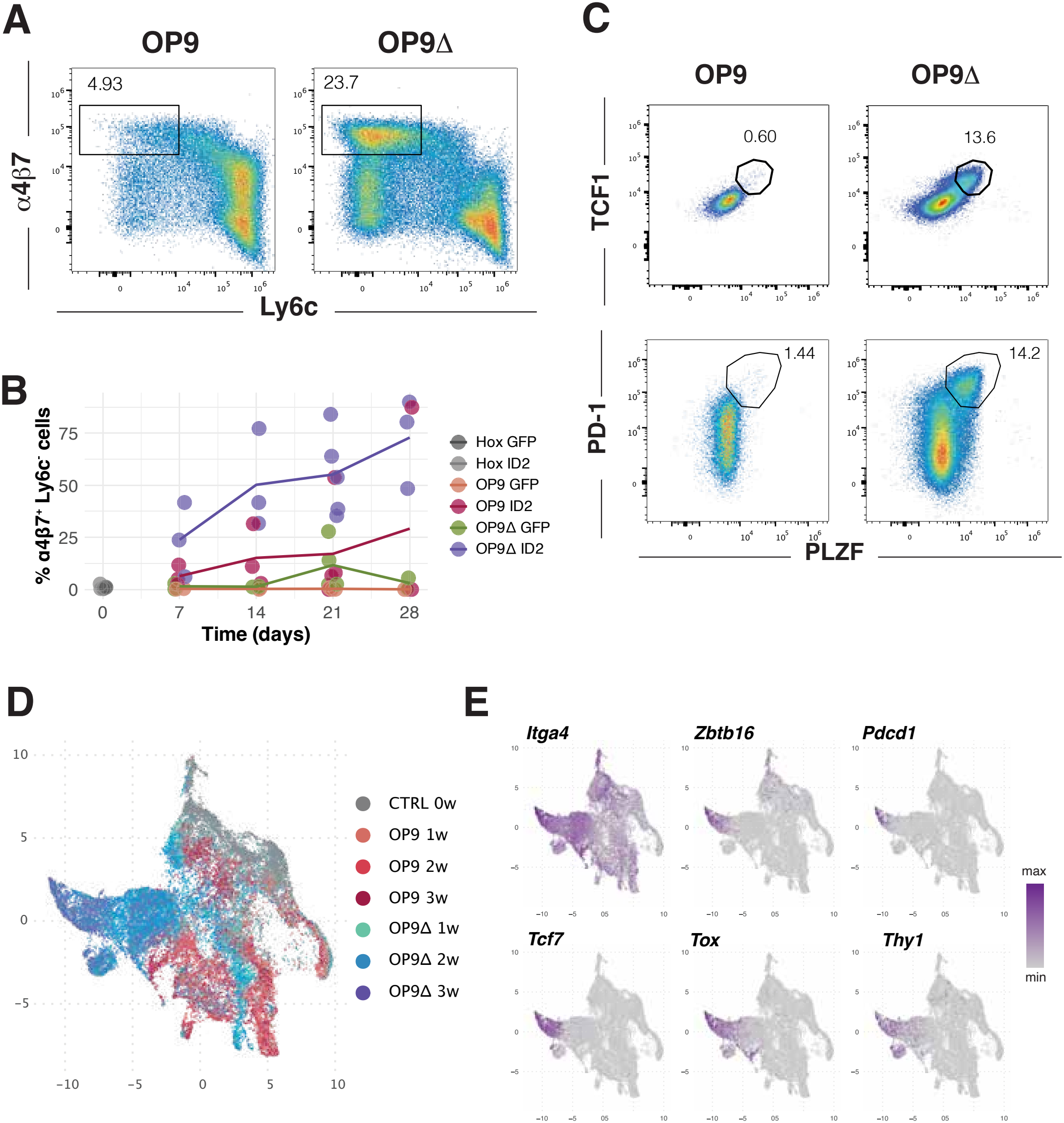
*In vitro* generation of ILCp. A. Id2-transduced NUPA10hd progenitors were cultured for 1 week on either OP9 or OP9-DL1 monolayers and analysed by flow cytometry. Plots gated on live GFP+ cells. B. Emergence of Ly6C- alpha4beta7+ cells after 1-4 weeks of culture. Percentages in B were analysed by a linear mixed model on logit-transformed frequencies with vector, stroma and culture week as fixed effects and the individual culture as a random intercept (Holm-adjusted contrasts): Id2 vs empty vector, p = 0.030 on OP9 and p = 0.030 on OP9-DL1; OP9-DL1 vs OP9, p = 0.030 with Id2 and p = 0.033 with the empty vector (n = 4-6 independent cultures per condition). C. Flow cytometry analysis of GFP+ Ly6C- alpha4beta7+ after 1-4 weeks of culture on either OP9 or OP9-DL1 monolayers. D-E. UMAP projections showing culture condition and time point (D) and expression of key ILCp markers (E)

### *In vitro*-generated ILCp are bona fide ILC progenitors

Together, the surface phenotype and the single-cell transcriptome argued that the α4β7^+^ Ly6C^−^ cells generated on OP9-DL1 correspond to ILCp.

To substantiate this identity, we first computed a score for an ILC-specific transcriptional module. The cluster characterized by high expression of key ILCp markers showed markedly higher module scores (Fig. 2A). To test how *in vitro*-generated ILCp-like cells compare to *ex vivo* ILCps, we integrated our *in vitro* dataset with published scRNA-seq data of *ex vivo* ILCp isolated from Tcf7-GFP reporter mice [2]. *In vitro*-generated cells overlapped extensively with *ex vivo* ILCp on the joint UMAP embedding and matched the expression of key ILCp markers (Fig. 2B, C).

**Figure 2.**
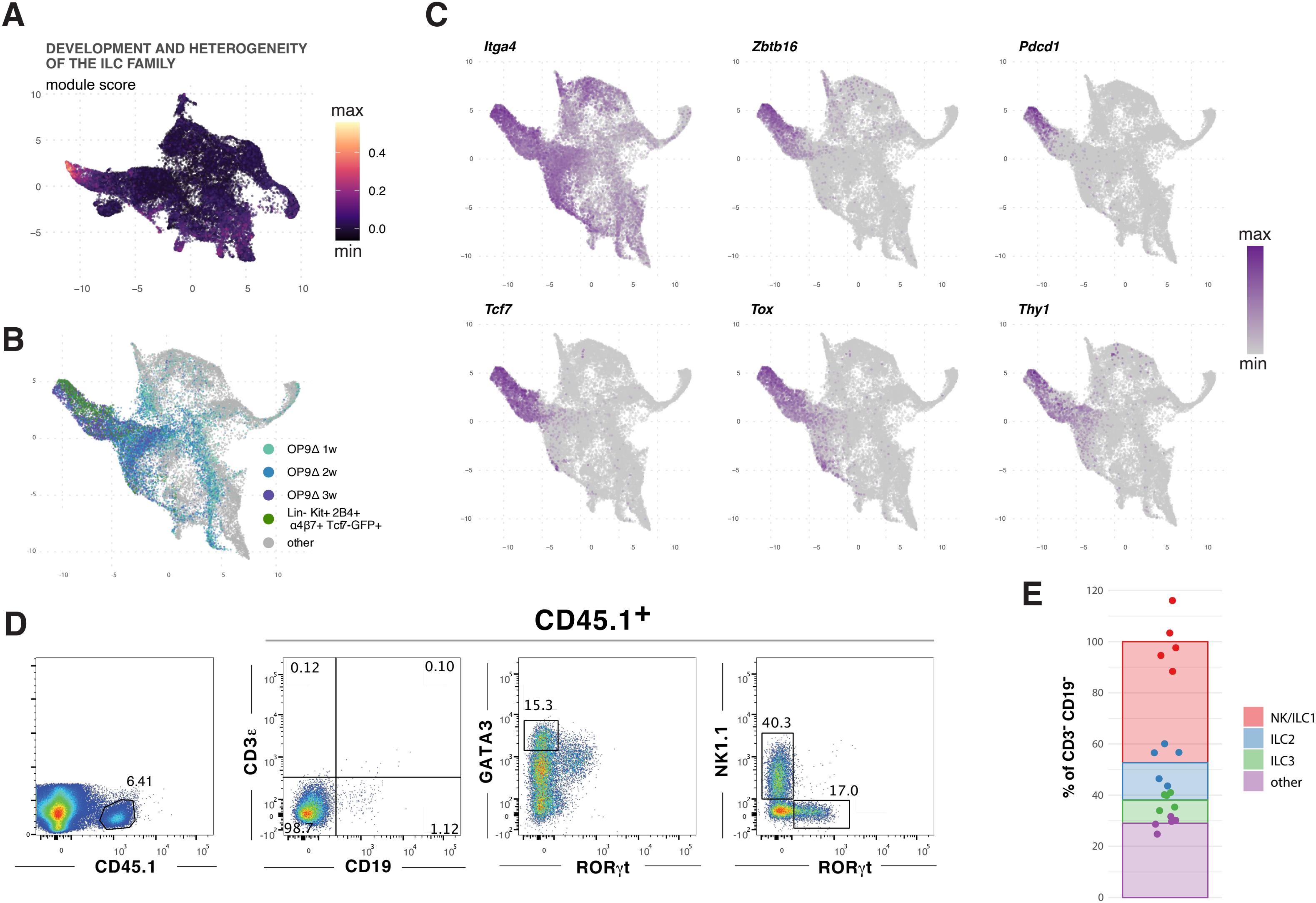
*In vitro* generated ILCps are bona fide ILC progenitors. A. UMAP projection of the ILC-specific transcriptional module score. B-C. UMAP plot of NUPA10hd progenitors integrated with *ex vivo* Tcf7-GFP reporter positive ILCps [2] showing samples (B) or the expression of key ILCp markers (C). D. Id2-transduced NUPA10hd progenitors were cultured for 3 weeks on OP9-DL1 monolayers and 10^6 sorted GFP+ Ly6C- a4b7+ cells were injected into Rag2-/- Il2rg-/- mice. Cell suspensions from the lamina propria of the small intestine were analysed 6 weeks post transfer. Original gate is on living cells. E. Percentages of NK1.1+ (NK/ILC1), GATA3hi (ILC2) and Rorgt+ (ILC3) cells within CD45.1+ CD3e- CD19- gate. “Other” denotes donor-derived CD3ε^−^, CD19^−^, CD11b^neg/lo^, CD11c^neg/lo^, NK1.1^−^, GATA3^−^ and RORγt^−^ cells.

To establish identity beyond transcriptomic similarity, we next assessed the developmental potential of these cells *in vivo*. GFP^+^ Ly6C^−^ α4β7^+^ cells generated after three weeks on OP9-DL1 were sorted and transferred into lymphopenic RAG2 γc (Rag2^−^/^−^ Il2rg^−^/^−^) recipients, which were analyzed six weeks after transfer. Donor-derived cells, identified within the CD45.1^+^ CD3ε^−^ CD19^−^ gate, generated NK1.1^+^ NK cells/ILC1, GATA3^hi^ ILC2 and RORγt^+^ ILC3, together with a fraction lacking all three subset-defining markers (Fig. 2D, E). These “other” cells most likely represent immature or non-canonical ILCs, as no donor-derived CD3ε^+^, CD19^+^, CD11b^hi^ or CD11c^hi^ cells and no myeloid light-scatter profiles were detected (data not shown). Together, transcriptomic concordance with *ex vivo* ILCp and exclusive ILC reconstitution establish the *in vitro*-generated α4β7^+^ Ly6C^−^ cells as bona fide ILC progenitors.

### ILCp specification proceeds through a common ILC/DC progenitor stage, independent of an ALP/CLP-like state

To reconstruct the developmental path connecting the starting population to ILCp, we applied diffusion map embedding to our scRNA-seq dataset (Fig. 3A). The three leading diffusion components separated the cultures into five distinct branches corresponding to DCs (1,2), monocyte-macrophage/granulocyte branch (3), mast cells (4) and ILCp (5) (Fig. 3B, C). The most differentially expressed genes per branch defined coherent lineage programs (Fig. 3C): the two DC branches expressed DC-affiliated transcripts — branch 1 cDC1-like (*Xcr1, Fcrla, Ciita, H2-Eb1*) and branch 2 monocyte/DC2-like (*Csf1r, F13a1, Ctss*) — branch 3 expressed granulocyte-associated transcripts (*Cebpe, Lcn2, Camp, Ltf*), branch 4 mast-cell-associated transcripts (*Cpa3, Ms4a3, Adgrl4*), whereas the ILCp branch 5 expressed ILCp-defining transcripts (*Itga4, Zbtb16, Il18r1, Tcf7, Pdcd1*) (Fig. 3B–D). Diffusion pseudotime analysis resolved the complete ILCp development branch originating from the uncultured control population at the root, progressing through successive time points along the branch and terminating in mature ILCp (Fig. 3A, E). Genes most strongly associated with ILCp pseudotime ordered accordingly, with DC-affiliated transcripts peaking early on the branch and ILCp-affiliated transcripts rising toward maturity (Fig. 3G). The contribution of OP9-DL1 cultures to the ILC developmental branch increased steadily over the three-week culture period, whereas cells grown on OP9 showed the reverse trend (Fig. 3F).

**Figure 3.**
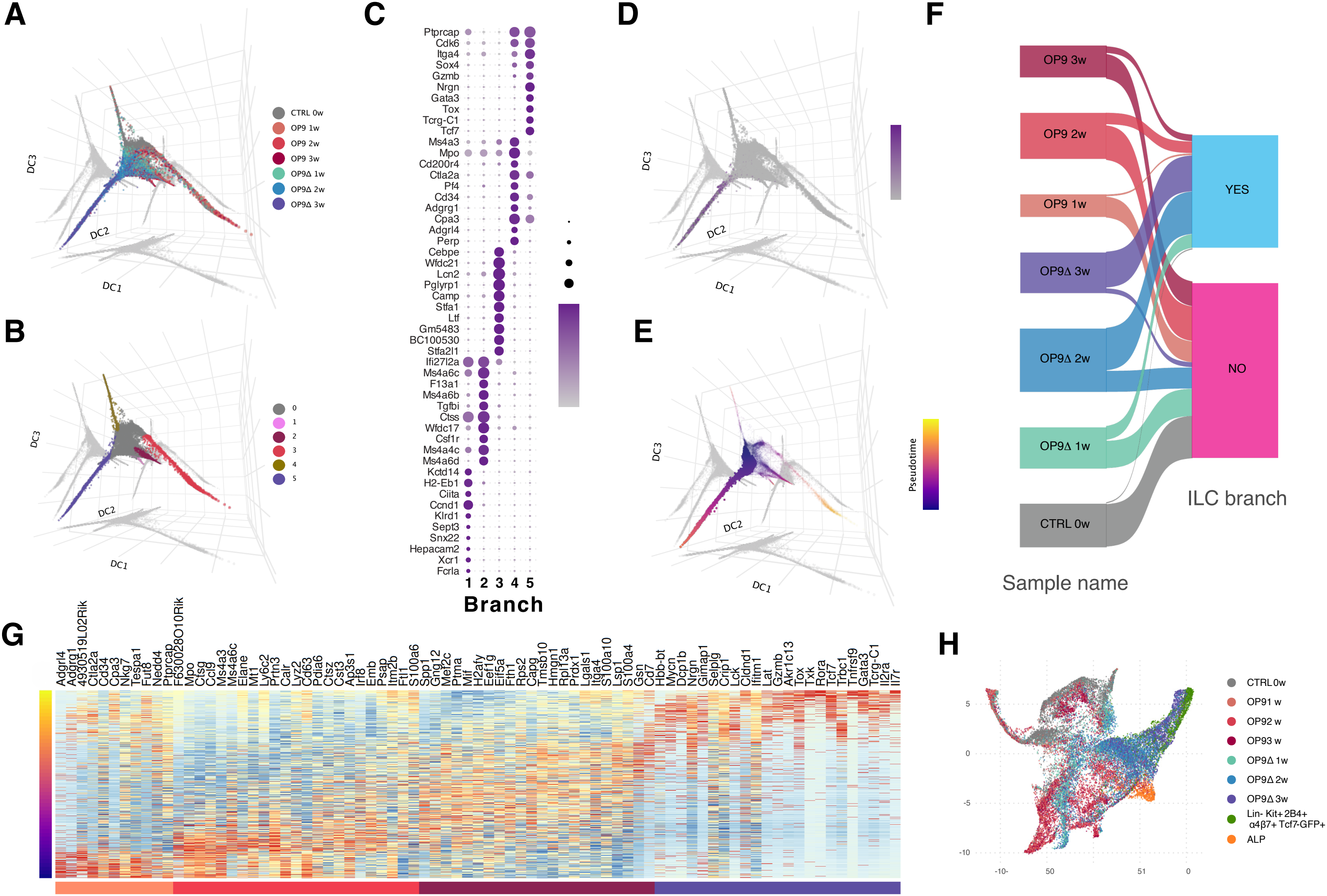
Developmental trajectory of ILCp progenitors. Diffusion map analysis of the scRNA-seq data from cultured Id2+ NUPA10hd cells. A. Three leading diffusion-component plots showing culture conditions. B. Branch allocation. C. Dot plot of the most differentially expressed genes per branch. D. Expression of Tcf7. E. Complete ILCp branch and its diffusion pseudotime (large solid dots). F. Sankey plot of sample contributions to the complete ILCp branch. G. Heatmap of the genes most strongly associated with ILCp development pseudotime. H. UMAP projection of Id2+ NUPA10hd cells integrated with *ex vivo* Tcf7-GFP+ ILCps and Lin- Kit+ 2B4+ a4b7- Flt3high IL-7Ra+ ALPs [2].

Notably, the relatively early cells on the ILCp branch co-expressed DC-lineage markers — *Irf8* among them — that were then progressively lost as ILCp maturation proceeded (Fig. 3C, G). This mixed-potential stage — lymphoid specification carried by an ILCp program running alongside transient DC-affiliated transcription — is consistent with the reported DC potential of ALPs [2] and with the shared developmental ground of DCs and ILCs [21–23]. We therefore refer to this branching point of the ILCp and DC trajectories as a common ILC/DC progenitor stage (a bipotent ILC/DC stage).

Because ALPs can generate ILCs *in vivo* [2–3, 19, 24–25], we asked whether the ALP/CLP population participates in the trajectory observed here. We integrated published data of *ex vivo* ALPs (Lin^−^ c-Kit^+^ 2B4^+^ α4β7^−^ Flt3^high^ IL-7Rα^+^) from Tcf7-GFP reporter mice [2] into our dataset. Whereas *ex vivo* Tcf7-GFP^+^ ILCp from the same study mapped onto the *in vitro* ILCp branch, ALPs showed no substantial overlap with the trajectory, with only rare cells mapping onto transitional states (Fig. 3H). Within this system, ILCp specification therefore proceeds largely independently of an ALP/CLP-like transcriptional state; we emphasize that this conclusion is restricted to our *in vitro* setting and does not exclude ALP-dependent routes of ILC generation *in vivo* [2–3, 19, 24–25].

### The *in vitro* trajectory predicts *ex vivo* ILCp subsets and assigns developmental age

The high temporal resolution of the *in vitro* transcriptional trajectory provided a framework to assign developmental age to ILC progenitors from markers accessible to flow cytometry. We charted the dynamics of canonical ILCp markers along the developmental pseudotime (Fig. 4A): *Il18r1, Pdcd1, Zbtb16, Tcf7, Tox, Gata3* and *Thy1* rose progressively along pseudotime, whereas DC-affiliated marker *Irf8* peaked in the earliest progenitors and declined as maturation proceeded. *Kit* expression followed the inverse course — high at the root of the trajectory, dropping to a minimum as the earliest progenitors pass through the Ly6C^−^ α4β7^−^ to α4β7^+^ transition, and rising again as bona fide ILC development begins. The reconstructed ILCp branch spans the full developmental continuum from early undifferentiated progenitors to the most mature ILCp. In order to facilitate the comparison with flow cytometry data that focuses on Ly6C^−^ α4β7^+^ cells, we therefore located on the pseudotime axis the transition at which Ly6c2 is downregulated while Itga4 and Itgb7 are induced (dashed line, Fig. 4A, B).

**Figure 4.**
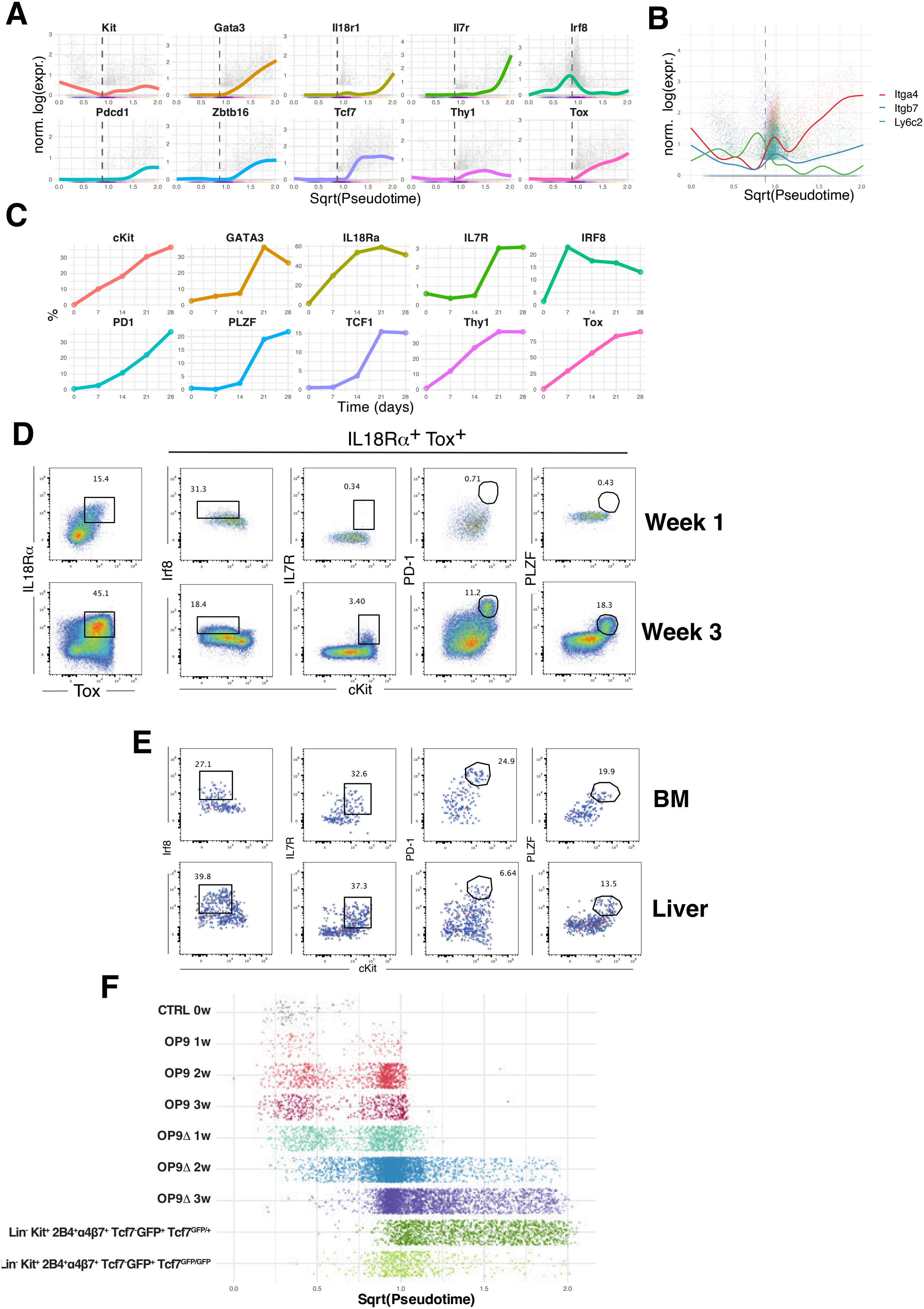
Reconstruction of ILCp development *in vitro* predicts *in vivo* ILCp states. A-B. Dynamics of gene expression along the developmental pseudotime. C. Marker expression (%) in GFP+ Ly6c- a4b7+ cells cultured one to four weeks on OP9-DL1 and analysed by flow cytometry. D. Flow cytometry analysis of cultured Id2+ NUPA10hd cells. Primary gate is live GFP+ Lin- Ly6c- cells. E. Representative flow cytometry analysis of cells isolated from BM and liver of adult C57BL/6 mice (n=4). Plots gated on live Lin- Ly6c- IL18Ra+ Tox+ cells. F. Pseudotime prediction for *ex vivo* Tcf7-GFP reporter+ Tcf7-sufficient and -deficient ILCp based on *in vitro* ILCp dataset.

To determine whether the temporal dynamics of the transcriptionally defined markers could be recapitulated at the protein level, we cultured GFP^+^ Ly6C^−^ α4β7^+^ cells on OP9-DL1 over a period of one to four weeks and analyzed them by multiparameter flow cytometry (Fig. 4C). Indeed, the temporal changes in marker expression recapitulated the developmental progression inferred from pseudotime analysis. c-Kit^lo/-^ Irf8^hi^ early ILCp predominated in the first week, whereas IL-18Rα^+^ Tox^+^ PLZF^+^ IL7R^+^ late ILCp progressively expanded over the culture period (Fig. 4C, D). Notably, c-Kit showed the most linear upregulation by flow cytometry, making c-Kit expression a convenient single-surface-marker proxy for the developmental pseudotime of ILCp; c-Kit-stratified progenitor subsets also differ in their transcriptional programs *in vivo* [12]. Consistent with this, we observed a strong upregulation of IL7R, PD-1 and PLZF in c-Kit^hi^ cells after 3 weeks of culture, whereas IRF8 expression remained restricted to the c-Kit^lo/-^ compartment (Fig. 4D).

Having validated the *scRNA*-seq-based *in vitro* trajectory by flow cytometry, we applied the same strategy to characterise ILC progenitors isolated *ex vivo* from BM and liver of C57BL/6 mice. c-Kit-stratified analysis of Lin^−^ Ly6C^−^ IL-18Rα^+^ Tox^+^ *ILCp* reproduced *in vivo* the expression pattern established *in vitro*: IRF8^+^ cells fell within the c-Kit^lo^ compartment, matching the earliest stage of the *in vitro* trajectory, whereas IL7R^+^, PD-1^+^ and PLZF^+^ cells localized to the c-Kit^hi^ side, matching its later phase. The identical marker-to-compartment assignment in both organs extends the *in vitro* staging to primary progenitors — *ex vivo* ILCp follow the same developmental order along the c-Kit axis, and the markers that index developmental age in culture do so in the animal as well (Fig. 4E).

Finally, we asked whether the *in vitro*-derived trajectory can serve as a predictive tool for assigning developmental age to ILCp from *ex vivo* scRNA-seq data. To predict developmental age beyond our *in vitro* data, *ex vivo* scRNA-seq data of Tcf7-GFP^+^ ILCp from Tcf7-sufficient and Tcf7-deficient mice [2] were integrated with our dataset, and their pseudotime along the ILCp branch was predicted by a generalized additive model fitted on *in vitro* cells (Fig. 4F). In the projection, Tcf7-deficient ILCp were assigned earlier predicted pseudotime positions than their Tcf7-sufficient counterparts — consistent with TCF-1 driving progression along the ILCp trajectory rather than specifying the ILCp program (Fig. 4F). Together, these results demonstrate that the *in vitro* reconstruction captures the *in vivo* ILCp differentiation program with sufficient fidelity to stage *ex vivo* progenitors — a reference use for which rare, hard-to-obtain *in vivo* populations can be placed on a continuous developmental axis.

## Discussion

Here we show that our model of *in vitro* ILC differentiation recapitulates key features of physiological ILC development with sufficient fidelity and serves as a reference for inferring developmental stages and cellular identities. Starting from NUPA10hd-immortalized hematopoietic progenitors, forced Id2 expression and culture on OP9-DL1 stroma generated bona fide ILCp — molecularly concordant with *ex vivo* ILCp and exclusively ILC-restricted after adoptive transfer into recipient mice. Diffusion-map reconstruction of the scRNA-seq dataset resolved the specification path into a continuous ILCp branch with assigned pseudotime, revealed a common ILC/DC progenitor stage, and showed that specification in this system proceeds largely independently of an ALP/CLP-like transcriptional state. Applied as a scaffold, the trajectory resolved early and late ILCp by flow cytometry and assigned developmental ages to *ex vivo* progenitors.

*In vivo* ILC progenitors are rare, asynchronously developing, and operationally defined by marker combinations, which has made their staging — and the comparison of progenitor populations across studies, tissues and mutant backgrounds — inherently ambiguous. An *in vitro* system in which development is synchronized by the culture clock provides a continuous, internally ordered reference axis; mapping any *ex vivo* population onto this axis assigns it a developmental age. This complements single-cell studies of ILC development, which describe trajectories but anchor them to discrete time points of ontogeny rather than to a continuous reference [26–29]. The practical implication is illustrated by the use of c-Kit as a proxy for the developmental age. It serves as a single, readily quantifiable surface marker that tracks developmental pseudotime, turning the trajectory into a transferable cytometric reference. Moreover, the canonical IL-7Rα^+^ (CD127^+^) ILCp phenotype used in most studies [17, 24–25, 30] corresponds to the late segment of our trajectory: early ILCp remain IL-7Rα^lo/-^, with IL-7Rα^+^ cells expanding only in the late, c-Kit^hi^ compartment (Fig. 4D). IL-7Rα-based ILCp definitions thus plausibly narrow the field’s view to late ILCp, excluding earlier progenitors.

Our reconstruction adds a systems-level view to the long-standing question of how ILCs relate to other lymphoid and myeloid lineages. The transient co-expression of DC-associated programs — including *Irf8* — by early ILCp, and their progressive loss upon ILCp maturation, is consistent with the documented DC potential of ALPs [2] and with the shared developmental ground between DCs and ILCs implied by the reclassification of pDCs as innate lymphocytes [23] and by early progenitor studies [21]. That ALPs did not show a substantial overlap with any transitional state of the *in vitro* trajectory is noteworthy, because ALPs were shown to generate ILCs upon adoptive transfer *in vivo* [2–3, 19, 24–25]. The overlap was not, however, strictly absent: rare ALPs did map onto transitional states of the trajectory (Fig. 3H), and these cells allow two readings — they may represent artifacts of dataset integration and clustering, or they may identify the genuine, rare contributors to ILC development, which would reconcile the non-overlap of the bulk population with the ILC-generating capacity of ALPs *in vivo*. This apparent discordance is plausibly a consequence of marker-restricted sampling: the ALP phenotype includes IL-7Rα as a defining marker [2], whereas progenitors upstream of the committed ILCp segment are likely IL-7Rα^low/−^, consistent with IL-7Rα marking the late rather than the early segment of the developmental continuum (see above). Under this interpretation, IL-7Rα-centered gating of ALPs enriches for the fraction of the population least likely to represent the upstream entry route. We therefore consider the non-overlap informative but not conclusive: together with the successful integration of Tcf7-GFP^+^ ILCp from the same study, it indicates that the *in vitro* system faithfully reproduces the committed ILCp segment of the pathway, while its upstream entry routes — and the gating conventions required to capture them — remain open questions [31–32].

Re-interpretation of published data illustrates the framework’s use: Tcf7-deficient ILCp mapped to earlier pseudotime positions than their Tcf7-sufficient counterparts, supporting a model in which TCF-1 enforces progression along the ILCp trajectory rather than specification of the lineage itself [2, 4]. In preliminary comparisons, BM and liver ILCp occupied distinguishable positions along the trajectory; deducing whether local progenitor pools differ in maturational composition requires dedicated analysis.

Several limitations qualify these conclusions. Most importantly, the efficient induction of the ILCp program in our *in vitro* system depends on forced Id2 expression, which bypasses the physiological mechanisms that induce endogenous Id2; it also leaves open to what extent supraphysiological Id2 shapes the reconstructed trajectory. The non-ILCp elements of the culture appeared normal by their markers despite forced Id2 expression. Second, the entire trajectory is reconstructed *in vitro*: this is the principal limitation, and it is one the reduced culture system imposes regardless of the progenitor source — an artificial stromal environment and a selective cytokine cocktail would constrain any such reconstruction. Despite these limitations, our main reason for confidence lies in the transcriptomic concordance of the generated ILCp: their close match to *ex vivo* ILCp indicates that the pathway converges on the authentic ILCp state. Third, ontogeny translates imperfectly: fetal-liver-derived and HSC-independent waves of ILC generation may follow routing different from the adult-type program reconstructed here [28, 33–35].

An equivalent *in vitro* reconstruction of human ILCp development would be similarly informative and of translational value, potentially supporting cell-based therapeutic applications of human ILCs, building on *in vitro* routes established on stromal platforms [36].

Altogether, this work establishes a reference trajectory of ILC development — a framework capturing the entire continuum of ILCp development, within which any progenitor population, however rare or transient, is no longer an isolated snapshot but a position measured in developmental time.

## Acknowledgements

We thank the staff of the Flow Cytometry Core Facility and the animal facility of the Department of Biomedicine (DBM), University of Basel, for their support. We further thank the staff of the Genomics Facility Basel. We are grateful to all members of the Developmental Immunology laboratory for helpful discussions. We also acknowledge former laboratory members Anne Bärenwaldt and Madeleine Vollmer for their early exploratory attempts to generate ILCs from immortalized progenitor cultures.

## Author contributions

G.T.: Conceptualization, Formal analysis, Funding acquisition, Investigation, Methodology, Software, Supervision, Visualization, Writing – original draft, Writing – review & editing; Z.R., D.S. and A.P.: Formal analysis, Investigation, Methodology, Writing – review & editing; D.F.: Funding acquisition, Supervision, Writing – review & editing.

## Declaration of generative AI and AI-assisted technologies in the manuscript preparation process

Earlier drafts were developed with a self-hosted gemma-4:26b model (Ollama/Open-WebUI), and the final text was drafted and revised with the Hermes Agent harness running GLM 5.3 Flash via ollama.com (zero-data-retention policy), including claim and reference validation. The authors reviewed and edited all AI-assisted content and take full responsibility for the integrity and accuracy of the published work.

## Materials and Methods

### Mice

C57BL/6J mice, CD45.1-congenic B6.SJL-Ptprc^a^Pepc^b^/BoyJ mice and Rag2^−^/^−^Il2rg^−^/^−^ (RAG2 γc; B6.129S6-*Rag2*^tm1Fwa^ x B6.129P2-OlaHsd-*Il2rg*^tm1Krf^) mice were bred and maintained under specific pathogen-free conditions in the animal facility of the Department of Biomedicine, University of Basel. All animal experiments were conducted according to the Swiss Animal Protection Law and institutional guidelines and were approved by the Cantonal Veterinary Office Basel City. Male and female mice aged 5–12 weeks were used for all experiments and euthanized by terminal CO_2_ inhalation.

### NUPA10hd progenitors, Id2 transduction and stromal co-culture

OP9 and OP9-DL1 stromal cells [37] were maintained in Dulbecco’s modified Eagle medium (DMEM; Thermo Fisher Scientific) supplemented with 10% FCS (Gibco), 1% penicillin/streptomycin, 50 μM β-mercaptoethanol, 1× non-essential amino acids, 1× insulin-transferrin-selenium, 10 mM HEPES, 10 μg/mL kanamycin and 1 mM sodium pyruvate (all Gibco or Sigma-Aldrich) at 37°C and 5% CO_2_ and passaged at 80–90% confluence.

NUPA10hd-immortalized progenitors were generated as described [15]. In brief, BM cells from B6.SJL-Ptprc^a^Pepc^b^/BoyJ (CD45.1) mice were cultured in complete IMDM (Sigma-Aldrich) containing saturating amounts of IL-6- and SCF-supernatants (X63-IL-6 supernatant [Karasuyama and Melchers, unpublished; kindly provided by A. Rolink] and CHO-SCF supernatant [unpublished; kindly provided by J. Kirberg]). Three to four days later, cells were retrovirally transduced with a NUP98-HoxA10HD-encoding vector [kind gift of A. Rolink, University of Basel] delivered by retroviral particles from transiently transfected PlatE packaging cells [38]. Approximately 10 days after transduction, expanding cultures were enriched for early undifferentiated progenitors and maintained thereafter as NUPA10hd progenitors in complete IMDM with 5% SCF and 2% IL-6 supernatants. Where indicated, NUPA10hd progenitors were secondarily transduced with the Id2-encoding retrovirus pMY-ID2-IRES-GFP [39] (Id2 insert generated in house) or the empty-vector control pMY-IRES-GFP; transduced populations were used for co-culture without prior enrichment.

For differentiation on stroma, OP9 or OP9-DL1 monolayers were plated at ∼50% confluence in 6-well plates and irradiated with 50 Gy from a Cs-137 source 24 h later. Id2- or empty-vector-transduced NUPA10hd cells (1×10^4^ per well) were seeded onto irradiated monolayers in 2 mL IMDM with 5% FCS, supplemented with Flt3L, IL-2 and IL-7, supplied as culture supernatants of cytokine-producing cell lines; as batch activity varied, supernatant amounts were titrated for each batch and used at empirically determined saturating amounts. Cultures were passaged weekly for a total of 4 weeks: harvested cells were filtered (40 μm), enumerated (CASY TT cell counter; Roche Innovatis), 1×10^4^ re-seeded onto freshly irradiated monolayers with fresh cytokine medium, and the remainder analyzed by flow cytometry. Cultures were harvested at 0 (uncultured control), 1, 2 and 3 weeks and processed for scRNA-seq.

### Flow cytometry and cell sorting

For surface staining, 2×10^6^ cells were incubated with antibody cocktails diluted 1:1 in PBS with 2% FCS and 2.4G2 hybridoma supernatant (Fc block); viability was assessed with Zombie Green (BioLegend). For intracellular targets (TCF-1, IRF8, PLZF, GATA3, TOX; T-bet, EOMES, RORγt for the ILC readout panels), cells were fixed and permeabilized with the eBioscience Foxp3/Transcription Factor Staining Buffer Set. All incubations were performed at 4°C for 30 min protected from light; between steps, cells were washed twice. Compensation beads (BioLegend) were used for compensation setup. Samples were acquired on a BD Fortessa (BD) or Aurora (Cytek) and sorted on a BD Aria II (BD), and analyzed with FlowJo v10 (TreeStar). Antibody clones and suppliers are listed in Table S1. *Ex vivo* ILCp from BM and liver were identified as live Lin^−^ Ly6C^−^ IL-18Rα^+^ TOX^+^ cells, sequentially excluding CD11c^+^, CD19^+^, CD3ε^+^, Ly6C^+^, Ly6G^+^, Siglec-F^+^ and Siglec-H^+^ cells by individual gates.

### Isolation of lymphocytes from bone marrow, liver and small intestine lamina propria

BM was flushed from femurs and tibias into FACS buffer (PBS, 2% FCS, 2 mM EDTA). Livers were disrupted through a 100-μm strainer, washed twice, and mononuclear cells were enriched by Percoll density separation (40%/80%, 400 g, 30 min, room temperature); cells were collected from the interface and washed with FACS buffer. Cells were enumerated with a CASY TT cell counter (Roche Innovatis).

For isolation of lamina propria lymphocytes, the small intestine was placed in ice-cold PBS, cleared of fat and connective tissue, opened longitudinally, cut into 0.5–1 cm pieces and rinsed in cold PBS to remove feces. Pieces were incubated in Ca^2+^/Mg^2+^-free PBS supplemented with 10 mM HEPES, 5 mM EDTA and 5% FCS for 20 min at 37°C on a shaker, followed by vigorous shaking (10 s) to strip off epithelial cells; this pre-digestion was performed twice in total. Pieces were then incubated in Ca^2+^/Mg^2+^-free PBS for another 20 min at 37°C with shaking, and digested in gentleMACS C tubes containing 5 mL digestion medium (DMEM with 10 mM HEPES, 5% FCS, 0.025 mg/mL DNase I, 1 mg/mL Collagenase D and 0.5 mg/mL Dispase; all Roche) using the gentleMACS intestine program. Briefly spun tubes were filtered through 100-μm strainers into collection medium (DMEM with 5% FCS and 2 mM EDTA), washed with FACS buffer, and lymphocytes were enriched by isotonic Percoll density separation (40% over 80%, 400 g, 30 min, room temperature). Cells from the interface were washed with FACS buffer and enumerated (CASY TT cell counter).

### Adoptive transfer

GFP^+^ Ly6C^−^ α4β7^+^ cells from 3-week OP9-DL1 co-cultures were sorted and 1×10^6^ cells were transferred intravenously into non-irradiated Rag2^−^/^−^Il2rg^−^/^−^ recipients. Six weeks after transfer, recipients were euthanized and small-intestine lamina propria lymphocytes were isolated as described above and analyzed by flow cytometry: donor-derived cells were identified within the CD45.1^+^ CD3ε^−^ CD19^−^ gate, and ILC subset composition (NK1.1^+^ NK/ILC1, GATA3^hi^ ILC2, RORγt^+^ ILC3) was assessed within donor-derived ILCs.

### scRNA-seq

Co-culture harvests (weeks 0–3) were processed as single-cell suspensions using the 10x Genomics Chromium Single Cell 3’ Kit v2. Libraries were sequenced on two NextSeq 500 runs (75 cycles) and demultiplexed to gene–cell count matrices with Cell Ranger (v3.x) against the mm10 genome annotation.

### Computational analysis of scRNA-seq data

All analyses were performed in R 4.5.3 with scripts available at https://github.com/turchinovich/invitro_ilcp. Filtered count matrices were analyzed with Seurat 5.4 [40]: cells passing quality control (1,500–15,000 total counts; <30% mitochondrial reads) were retained; putative doublets (scDblFinder [41]) and clusters corresponding to stromal or otherwise contaminating cells were excluded. After log-normalization, the 2,000 most variable genes were selected, and data were scaled with regression of sequencing depth and the difference of S- and G2M-phase cell-cycle scores. The first 25 principal components were used for UMAP visualization, neighbor-graph construction and clustering.

Diffusion-map embedding and trajectory inference were performed with destiny [42–43]. Diffusion components (5) were computed from the 25-dimensional PC space and tips identified from the diffusion pseudotime (DPT) distance matrix. The ILCp tip was defined as the tip with predominantly OP9-DL1 sample membership (k-nearest neighbor classification over diffusion space); branch points were extracted along this tip, and the ILCp root defined as the branching point closest to the medoid of the 0-week sample in diffusion space. For rough branch assignment, cells whose DPT distance to the ILCp tip was smaller than or equal to the tip-to-root distance defined the ILCp branch; pseudotime was measured as DPT distance from the ILCp root. Additional branches were assigned analogously (branches 1–5: cDC1-like, monocyte/DC2-like, granulocyte, mast cell, ILCp). Gene expression dynamics along ILCp pseudotime were modeled by generalized additive models (tradeSeq [44], fitGAM with 9 knots, on variable genes with total counts > 500 within the ILCp branch): pseudotime-associated genes (Wald test) and start-vs-end kinetics defined the staged programs of the developing ILCp.

To compare *in vitro*-generated ILCp with *ex vivo* progenitors, the *in vitro* reference dataset was integrated with published scRNA-seq data of Tcf7-GFP^+^ ILCp and ALPs [2] using fastMNN mutual-nearest-neighbor batch correction (reducedMNN on PCA embeddings) [45]. ILC transcriptional module scores were computed from the WikiPathways gene set “Development and heterogeneity of the ILC family” (WP_DEVELOPMENT_AND_HETEROGENEITY_OF_THE_ILC_FAMILY) using Seurat’s AddModuleScore [40]. Developmental ages of *ex vivo* ILCp (Tcf7-sufficient and Tcf7-deficient) were assigned by projecting the integrated *ex vivo* cells onto the *in vitro* ILCp pseudotime using generalized additive modeling with the first 25 principal components as predictors.

### Statistics

Frequencies of GFP^+^ Ly6C^−^ α4β7^+^ cells were floored at 0.01% and logit-transformed prior to analysis. They were analyzed with a linear mixed model with culture week, vector (Id2 vs empty GFP) and stroma (OP9 vs OP9-DL1) as fixed effects, including the vector × stroma interaction, and individual culture as a random intercept. For each condition, 4–6 independent cultures were analyzed. The simple-effect contrasts reported in the Figure 1 legend (Id2 vs vector within each stroma; OP9-DL1 vs OP9 within each vector) were estimated as effects averaged over the four culture weeks and Holm-adjusted within contrast type.

## Data and code availability

Processed Cell Ranger count matrices (.h5) and all R analysis scripts are available at https://github.com/turchinovich/invitro_ilcp. Published scRNA-seq data of Tcf7-GFP^+^ ILCp and ALPs were obtained from GEO (accession GSE113767) [2].

---

**Supplementary Table S1.** List of used antibodies for flow cytometry.

| Antibodies | Clone | Dye | Company |
|---|---|---|---|
| α4β7 | DATK32 | APC | Biolegend |
| c-Kit | 2B8 | BV711 | Biolegend |
| c-Kit | 2B8 | PE-Cy7 | Biolegend |
| CD115 | T38-320 | BUV496 | BD Bioscience |
| CD11c | N418 | BUV661 | BD Bioscience |
| CD19 | 6D5 | BV605 | Biolegend |
| CD34 | RAM34 | AF700 | BD Bioscience |
| CD3e | 145-2C11 | BUV737 | BD Bioscience |
| CD45 | 30-F11 | BUV395 | BD Bioscience |
| CD45 | 30-F11 | PerCP Cy5.5 | Biolegend |
| Gata3 | TWAJ | BUV563 | eBioscience |
| IL-18rα | P3TUNYA | PE | eBioscience |
| IL-7rα | A7R34 | BV421 | Biolegend |
| IRF8 | V3GYWH | eFluor450 | Invitrogen |
| Ly6-c | HK1.4 | APC-Cy7 | Biolegend |
| Ly6-g | 1A88 | BUV805 | BD Bioscience |
| PD-1 | 29F.1A12 | BV785 | Biolegend |
| PLZF | D-9 | AF594 | Santa Cruz |
| Sca1 | D7 | BV510 | Biolegend |
| Siglec-F | E50-2440 | BV750 | BD Bioscience |
| Siglec-H | 551 | BUV615 | BD Bioscience |
| Sirpα | P84 | RB670 | BD Bioscience |
| TCF1 | C63D9 | AF532 | Cell signaling |
| Thy1.2 | 30-H12 | BV570 | Biolegend |
| TOX | NAN448B | R718 | BD Bioscience |

